# Revealing task-relevant communication between brain regions with contrastive communication subspaces

**DOI:** 10.64898/2026.12.28.777141

**Authors:** Eliezyer Fermino de Oliveira, Soyoun Kim, Renata Batista-Brito, Lucas Sjulson

## Abstract

Interactions between brain regions are often studied using communication subspaces, which identify low-dimensional activity patterns shared between regions. However, these methods commonly extract large movement-related fluctuations that mask the communication of task-relevant information. Here we describe the contrastive communication subspace (cCS) method, which addresses this problem by comparing a task condition to a baseline condition. cCS extracts the communication subspace with stronger coupling during task than baseline, minimizing the effect of movement-related fluctuations present in both conditions. We first demonstrate that cCS reduces movement contamination in multi-region Neuropixels recordings and recovers task-relevant information masked by a strong common input in a recurrent neural network model. We then apply cCS to published datasets, revealing communication subspaces that carry information about stimulus location in the mouse visual system and reach direction in the primate motor system. Implemented in an open-source Python package, cCS provides a computationally efficient approach to extracting task-relevant communication between brain regions.

## 1 Introduction

Several technological advances now allow recordings of hundreds to thousands of neurons across multiple brain regions simultaneously [1, 2, 3], enabling the study of how these regions interact during behavior. A widely used framework for analyzing these interactions is the communication subspace [4, 5], which proposes that only a small number of activity patterns in one region are related to the activity of another. Communication subspaces are typically estimated with methods such as reduced-rank regression (RRR) [4] and canonical correlation analysis (CCA) [6], and have been used to characterize interactions between cortical areas and across brain-wide networks [4, 7, 8, 9].

Although these methods identify the patterns most strongly coupled between two regions, a key limitation is that the strongest coupling is not necessarily the communication of interest. A large fraction of neural activity reflects global fluctuations that are shared across the brain, such as those related to spontaneous movements and arousal [10, 11, 12]. Because this activity is present across many regions, it can statistically couple them even when it carries no information about the task, and it can occupy the leading dimensions of the communication subspace between any two regions.

Consistent with this, in a recent study of brain-wide subspaces, the first dimension was more correlated with movement than any other dimension [9]. In a separate study, the leading CCA component for pairs of cortical areas reflected fluctuations shared across all eight areas imaged [13]. Weaker, task-relevant communication may then be found only in later dimensions, or missed entirely.

This issue is particularly important when testing how communication changes between conditions, such as different task contexts, behavioral states, or stages of learning [7, 9]. The usual approach is to estimate a communication subspace in each condition and then compare them. However, if the same global activity dominates both conditions, the two subspaces will appear similar even if a weaker communication channel has changed. Conversely, a change in movement or arousal between conditions could be mistaken for a change in communication. One solution is to measure global activity and regress it out, but this removes only what can be measured, and many sources, such as arousal or unobserved common inputs, are hard to measure directly.

Here we describe contrastive communication subspaces (cCS), a method that addresses this problem by comparing two conditions directly. Instead of finding the strongest coupling within one condition, cCS finds the patterns whose coupling is stronger in a condition of interest than in a baseline condition, relative to their total coupling. Global activity that is present in both conditions is therefore suppressed. cCS extends the approach we previously developed for single populations to pairs of regions, generalized contrastive PCA [14, 15]. It has no hyperparameters that need tuning and is implemented in the open-source `commsubspace` Python package.

We first show, in multi-region Neuropixels recordings, that the leading dimensions of conventional communication subspaces track the animal’s spontaneous movements, and that cCS removes this activity. We then use a recurrent network model, in which the true communication channel is known, to show that a strong common input hides this channel from the leading RRR dimensions, whereas cCS recovers it. Finally, we apply cCS to two published datasets. Between the mouse visual cortex and superior colliculus, conventional dimensions follow the animal’s movements, whereas cCS identifies a dimension that responds to contralateral stimuli. Between primate premotor and motor cortex, conventional dimensions are dominated by a signal common to all reaches, whereas cCS dimensions carry information about reach direction. Together, these results indicate that the leading dimensions of a communication subspace should not be assumed to reflect task-relevant communication, and that contrasting conditions provides a practical way to isolate it.

## 2 Results

### Contrasting two conditions separates task-related communication from shared global activity

Conventional communication subspace methods, such as RRR and CCA, find the patterns of activity that are most strongly coupled between two regions within a single condition. When both regions are modulated by the same global activity, such as movement or arousal, this activity can account for the strongest coupling, and the leading dimensions may reflect it rather than the communication of interest (Fig 1A, i). However, in many experiments the communication of interest is expected to be stronger in one condition than in another, for example during visual stimulation compared to the intervals between stimuli, whereas global activity is present in both. cCS uses this difference to separate them. It takes a condition of interest, *A*, and a baseline condition, *B*, and finds the pairs of activity patterns, one in each region, whose coupling is stronger in *A* than in *B* (Fig 1A, ii). Importantly, this difference is measured relative to the total coupling in both conditions (Fig 1A, iii). Without this normalization, patterns with strong coupling in both conditions, including those driven by global activity, could still dominate the result [15]. The first cCS dimensions are therefore those most enriched in condition *A* (see Methods). We next tested in four settings whether the leading dimensions of conventional communication subspaces reflect global activity, and whether cCS uncovers the communication that it masks.

**Figure 1:**
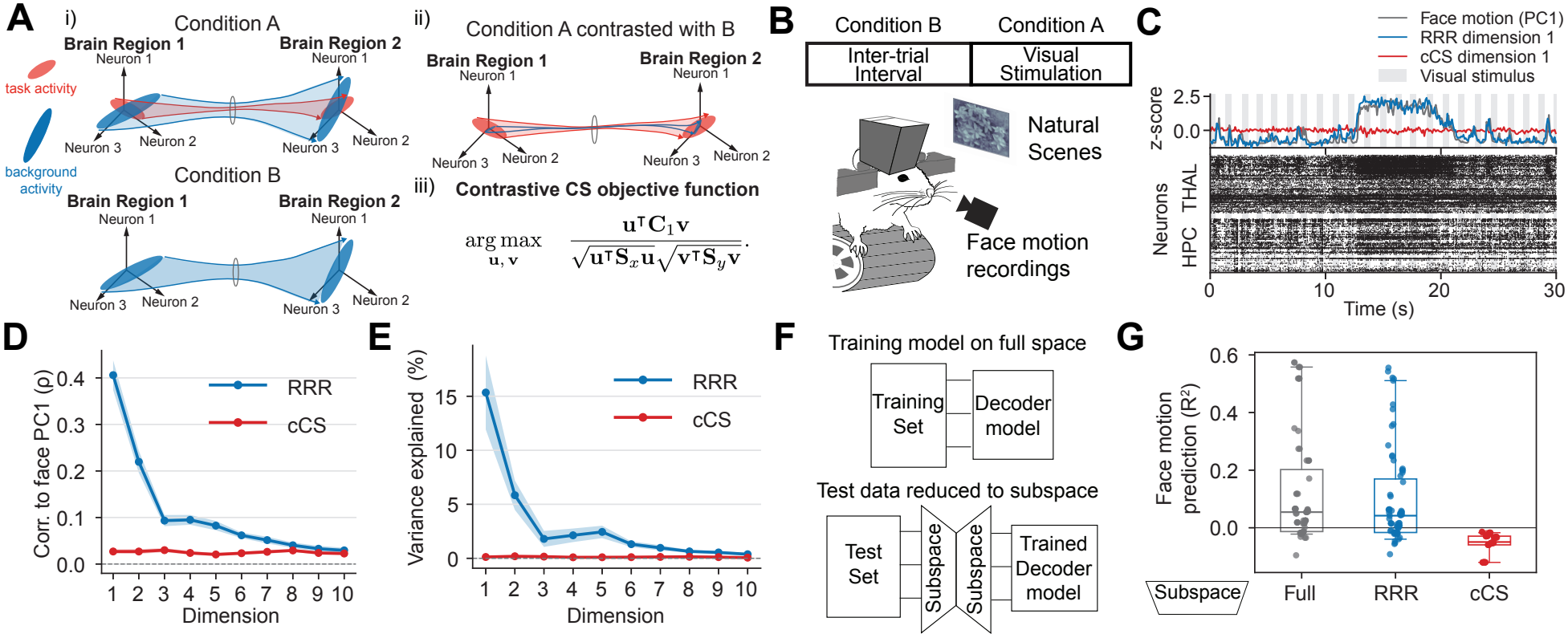
Contrastive communication subspaces suppress movement-related activity that dominates conventional communication subspaces. (**A**) Schematic of the problem. (i) In condition *A*, two brain regions covary both along task-related dimensions (red) and along high-variance background dimensions (blue). Conventional communication subspace methods find the dimensions with the strongest coupling between the regions, which are often the background dimensions. (ii) When condition *A* is contrasted with a condition *B* that shares the background activity, the shared coupling is suppressed and the coupling enriched in *A* is exposed. (iii) The cCS objective function (see Methods). (**B**) We analyzed previously published Neuropixels recordings [16] (8 sessions in 2 mice) presented with natural scene images (condition *A*) while face motion was recorded by video. Condition *B* consisted of the inter-stimulus intervals of the same protocol. Because stimuli and inter-stimulus intervals alternate every ∼1.4 s, slow behavioral fluctuations such as face motion are present in both conditions. (**C**) Example 30-s window of held-out activity from simultaneously recorded thalamic (THAL, 158 cells) and hippocampal (HPC, 144 cells) neurons. Top: first principal component of face motion (face PC1, gray) and the source-region activity projected onto the first RRR dimension (blue) and the first cCS dimension (red); gray shading marks visual stimuli. The first RRR dimension closely follows face motion (*r* = 0.94 in this window), whereas the first cCS dimension does not. The cCS trace is scaled by 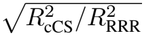 , the ratio of face-motion variance explained by the two methods, so that trace amplitudes reflect the face-motion content of each dimension. (**D**) Correlation between face PC1 and each subspace dimension in held-out data. The sign of each dimension was set so that its correlation in the training data was positive; a positive held-out correlation therefore indicates that the relationship generalizes. The leading RRR dimensions are correlated with face motion, whereas all cCS dimensions remain near zero. Mean± s.e.m. over 71 session × region-pair combinations (E) Percentage of held-out variance in each subspace dimension explained by face motion (cross-validated ridge regression from the top 20 face-motion components). Face motion explains ∼16% of the variance of the first RRR dimension, but less than 1% of any cCS dimension. Mean ± s.e.m. as in D. (**F**) Schematic of the decoding analysis. A decoder predicting face motion from the full source population is trained on training data; held-out activity is then reduced to the RRR or cCS subspace (projected onto the subspace and back to neuron space) before decoding. (**G**) Face-motion prediction (*R*^2^) in held-out data from the full population or from activity reduced to the RRR or cCS subspace, with the same number of dimensions for both methods. Each dot is one session × region-pair combination, averaged over cross-validation folds. Reducing activity to the RRR subspace preserves most of the face-motion information, whereas reducing it to the cCS subspace removes it (*R*^2^ ≤ 0, no better than predicting the mean).

### Leading dimensions of conventional communication subspaces track spontaneous movements, and cCS removes them

We first asked how much of a conventional communication subspace reflects global activity, using face motion as a measurable example. Spontaneous movements modulate activity across the whole brain [10, 11, 12], so we expected them to contribute to the coupling between most pairs of regions. We analyzed previously published Neuropixels recordings from awake head-fixed mice viewing natural scene images [16] (8 sessions in 2 mice), in which up to six regions were recorded simultaneously, and the face of the animal was recorded by video (Fig 1B). We fit RRR on the visual stimulation periods, and cCS contrasting these periods (condition *A*) with the inter-stimulus intervals (condition *B*). Because the two alternate every ∼1.4 s, slow fluctuations such as face motion are present in both conditions. All results were evaluated on held-out data.

The first RRR dimension closely followed the face motion of the animal (Fig 1C). This was consistent across all brain region combinations. The first two RRR dimensions were correlated with the first principal component of face motion (*ρ* ≈ 0.41 and 0.22, respectively Fig 1D). Face motion explained ∼16% of the held-out variance of the first dimension (Fig 1E). In other words, the strongest communication channel identified by RRR partly reflects the spontaneous movements of the animal, regardless of which regions are analyzed. In contrast, no cCS dimension was correlated with face motion (*ρ* < 0.05 for all dimensions; Fig 1D), and face motion explained less than 1% of the variance of any cCS dimension (Fig 1E).

Movement information could still be distributed across several dimensions, so we next asked how much of it each subspace retains as a whole. We trained a decoder to predict face motion from the full population, then reduced held-out activity to either the RRR or the cCS subspace, with the same number of dimensions, before decoding (Fig 1F). The RRR subspace preserved most of the face-motion information available in the full population (median held-out *R*^2^ of 0.04 vs. 0.05; Fig 1G). However, no face motion could be decoded from the cCS subspace (median *R*^2^ = −0.05, maximum −0.02). In summary, movement-related activity is concentrated in conventional communication subspaces, and cCS removes it without measuring movement.

### cCS recovers a communication channel masked by shared input in a network model

The previous analysis shows that cCS removes global activity, but not whether the identified dimensions capture communication between regions, because the true communication is unknown in experimental data. We therefore built a model in which it is known, consisting of two recurrent networks that represent a primary and a higher sensory area (Fig 2A). On each trial, the primary area received weak sensory evidence for one of two labels (Fig 2B), which could reach the higher area only through the connections between the areas. We trained these connections, together with a readout of the higher area, to report the label. Both areas also received the same 10-dimensional common input, which carried no information about the label but drove correlated activity in both areas, similar to the global fluctuations in the experimental data (Fig 2C). Training was stopped at 60% accuracy, so that the label was transmitted through a weak channel (Fig 2D). For cCS, condition *A* was the evidence window, and condition *B* was the preceding inter-trial interval, which contains only the common input (Fig 2E).

**Figure 2:**
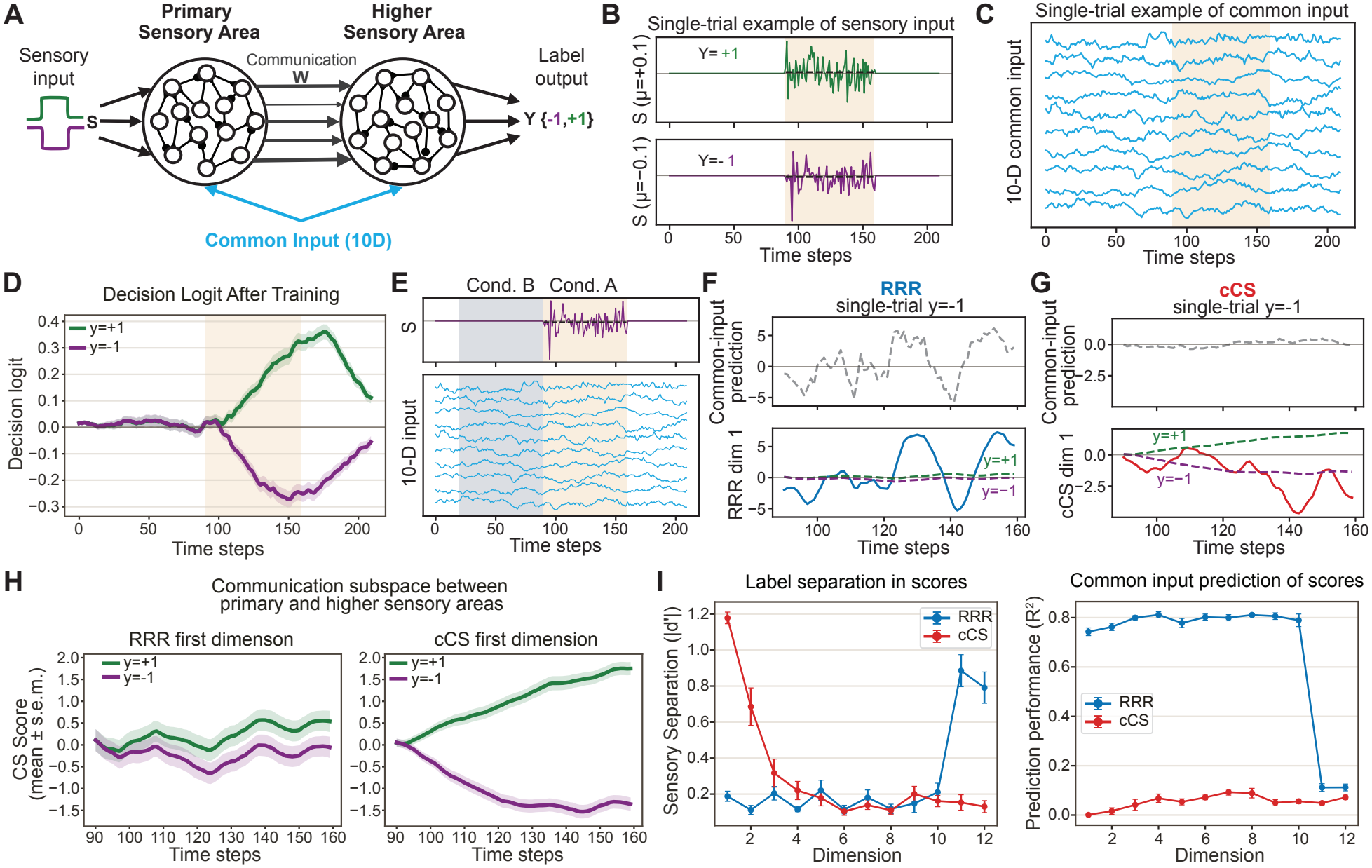
Contrastive communication subspaces recover task-related communication masked by a strong common input. **(A)** Model of two recurrent networks of 200 units each, representing a primary and a higher sensory area. Sensory evidence *S* reaches only the primary area and can influence the higher area only through the inter-areal connections **W**, which were trained together with a readout of the higher area to report the label *Y* ∈ {−1, +1}. Both areas also receive the same 10-dimensional common input, which drives correlated activity in both areas but carries no information about the label. **(B)** Sensory input on example trials with *Y* = +1 (green) and *Y* = −1 (purple). The evidence is weak: Gaussian noise with a mean of ±0.1 times its standard deviation, delivered only during the evidence window (shaded). **(C)** The 10 common-input signals on one example trial. The common input is present throughout the trial and is independent of the label. **(D)** Decision logit of the readout after training, separated by label (mean ± s.e.m. over 600 test trials of one example network). Training was stopped once test accuracy reached 60%, so the network extracts the label from weak evidence. **(E)** Definition of the conditions contrasted by cCS. Condition *A* is the evidence window, which contains both sensory and common input; condition *B* is the preceding inter-trial interval of equal length, which contains only the common input. **(F)** Single *Y* = −1 trial projected onto the first RRR dimension. Top: the score predicted from the common input alone by a linear model trained on the other trials. Bottom: the RRR score (blue) together with the mean score of *Y* = +1 (green, dashed) and *Y* = −1 (purple, dashed) trials. The first RRR dimension follows the common input and carries little label information. **(G)** Same as F for the first cCS dimension. The common input predicts almost none of the cCS score, which instead drifts toward the mean of its label. **(H)** Trial-averaged projections onto the first RRR (left) and cCS (right) dimensions during the evidence window, separated by label (mean ± s.e.m. over trials). The sign of each dimension was set so that *Y* = +1 trials lie above *Y* = −1 trials. The label separation in the RRR projection is masked by large fluctuations from the common input, whereas the cCS projection separates the labels throughout the evidence window. **(I)** Left: label discriminability |*d*′| for each subspace dimension. The label is carried by the leading cCS dimensions, but appears in RRR only in dimensions 11–12, after the 10 dimensions of the common input. Right: variance of each subspace dimension explained by the common input (*R*^2^). The first 10 RRR dimensions are largely predicted by the common input (*R*^2^ ≈ 0.8), whereas no cCS dimension is. Both measures were computed on 600 held-out trials per network, which were not used to fit the subspaces. Mean ± s.e.m. over 10 independently trained networks; RRR rank was fixed at 12.

The first RRR dimension followed the common input on individual trials, whereas the first cCS dimension did not (Fig 2F–G). Averaged across trials, the first cCS dimension separated the two labels throughout the evidence window, whereas the first RRR dimension showed this separation masked by fluctuations driven by the common input (Fig 2H). This was consistent across 10 independently trained networks, evaluated on trials that were not used to fit the subspaces: label discriminability in the first dimension was |*d*′| = 0.98–1.32 for cCS and 0.05–0.32 for RRR (Fig 2I, left; two-sided Wilcoxon signed-rank test, *p* = 0.002, *n* = 10 networks). The common input predicted most of the variance of the first 10 RRR dimensions (held-out *R*^2^ ≈ 0.8), but less than 10% of the variance of any cCS dimension (mean over networks; Fig 2I, right). Before training, the first cCS dimension carried no label information (|*d*′| ≤ 0.01 in all networks), indicating that cCS extracts communication learned during training.

Importantly, the label information was not absent from the RRR subspace. It appeared in dimensions 11 and 12, immediately after the 10 dimensions of the common input (mean |*d*′| = 0.89 and 0.79; Fig 2I, left). We could only identify these dimensions because we knew the dimensionality of the common input and which variable to look for, which is not typically the case for experimental data. An analysis restricted to the leading dimensions would conclude that the two areas communicate only the common input. cCS instead places the task-related communication in its leading dimensions, without prior knowledge of the shared activity.

### cCS separates stimulus-evoked from movement-related activity between visual cortex and superior colliculus

We next asked whether the same problem arises during a task, when movements are closely linked to the sensory stimulus. We analyzed recordings from the International Brain Laboratory [3], in which mice reported the side of a visual grating of varying contrast by turning a wheel (Fig 3A), with simultaneous recordings in primary visual cortex (VISp) and superior colliculus (SC). VISp projects directly to SC, and both regions respond to contralateral stimuli, but both are also modulated by movement [17]. We used the period from stimulus onset to just before the first wheel movement as condition *A*, and the inter-trial interval as condition *B*.

**Figure 3:**
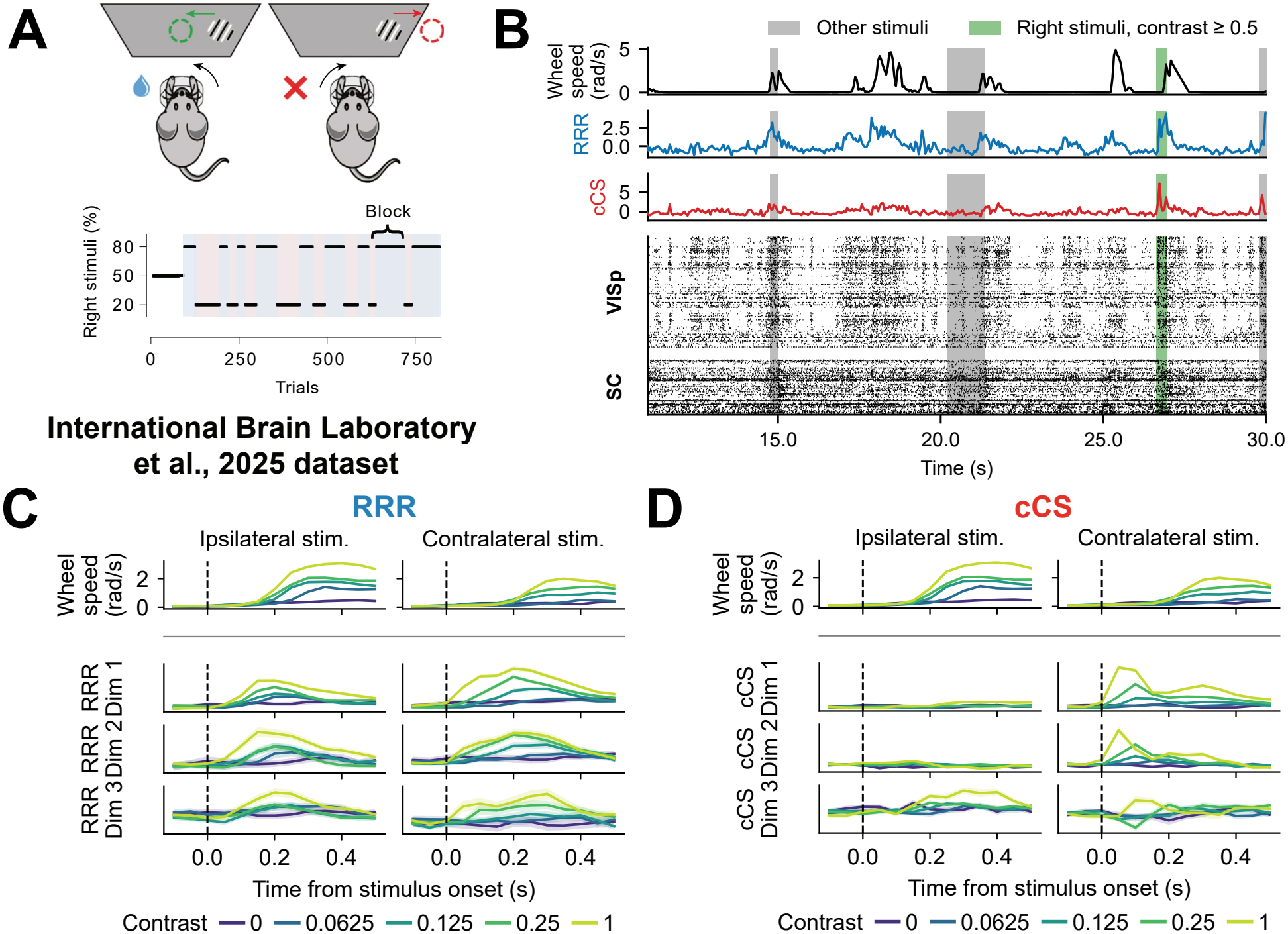
Contrastive communication subspaces reveal contralateral stimulus-evoked communication between visual cortex and superior colliculus that is obscured by movement-related activity. (**A**) Task and dataset of the International Brain Laboratory [3]. Mice turned a wheel to move a grating of varying contrast, presented on the left or right side, to the center of the screen. Correct choices were rewarded with water. Top: example correct (left) and incorrect (right) trials. Bottom: after an initial unbiased block (50% right stimuli), the probability of a right stimulus alternated between 20% and 80% in blocks of trials. (**B**) Example 19-s window from one session with simultaneous recordings in primary visual cortex (VISp, left hemisphere) and superior colliculus (SC). From top to bottom: wheel speed, VISp activity projected onto the first RRR dimension (blue) and the first cCS dimension (red), and spike rasters of VISp and SC units. Shading marks stimulus presentations (green: right, i.e. contralateral, stimuli with contrast ≥0.5; gray: all other stimuli). The RRR projection fluctuates with wheel movements, whereas the cCS projection responds transiently to high-contrast contralateral stimuli. The window was selected post hoc. (**C**) Wheel speed (top) and VISp activity projected onto the first three RRR dimensions (bottom), aligned to stimulus onset and separated by stimulus side (ipsilateral or contralateral to the recorded VISp) and contrast. RRR was fit on the stimulus period of each trial (from stimulus onset to 50 ms before the first wheel movement). All three RRR dimensions respond to stimuli on both sides with a time course similar to the wheel speed. (**D**) Same as C for the first three cCS dimensions, which contrast the stimulus period (condition *A*) with the inter-trial interval (condition *B*). The first cCS dimension responds rapidly and in a contrast-graded fashion to contralateral stimuli, but only weakly to ipsilateral stimuli, even though wheel speed is graded by contrast on both sides; the second and third cCS dimensions are not graded by contrast. In C and D, the sign of each dimension was set so that its response to high-contrast contralateral stimuli is positive, and traces are mean ±s.e.m. over trials (contrasts 0, 0.0625, 0.125, 0.25 and 1: *n* = 33, 43, 55, 71, 42 ipsilateral and *n* = 26, 47, 56, 51, 50 contralateral trials).

In the example session, the first RRR dimension fluctuated with the wheel movements of the animal, whereas the first cCS dimension responded transiently to high-contrast contralateral stimuli (Fig 3B). Aligned to stimulus onset, the first three RRR dimensions responded to stimuli on both sides, with a slow time course that resembled the wheel speed (Fig 3C). The response of the first RRR dimension increased with contrast on both sides (Spearman *ρ* = 0.59 contralateral and 0.43 ipsilateral), as did the wheel speed (0.53 and 0.42). In contrast, the first cCS dimension responded within ∼100 ms of contralateral stimuli and was strongly graded by their contrast (*ρ* = 0.70), but only weakly by the contrast of ipsilateral stimuli (*ρ* = 0.16; Fig 3D). Because the wheel speed was graded by contrast on both sides, this lateralized response is not explained by movement alone.

### cCS separates reach direction from a movement signal common to all reaches in premotor and motor cortex

In the previous examples, the global activity was unrelated to the task or present in both conditions. We next asked whether cCS is also useful when the dominant shared activity is generated by the behavior under study. During reaching, the largest component of motor cortical activity is a condition-invariant signal, which reflects the timing of the movement but not its direction [18]. We therefore expected this signal to dominate the conventional communication subspace between dorsal premotor cortex (PMd) and primary motor cortex (M1). We analyzed simultaneous PMd and M1 recordings from two monkeys performing a delayed reaching task [19] (Fig 4A), with the movement epoch as condition *A* and the hold epoch before target onset as condition *B*. All subspaces were evaluated on held-out trials.

**Figure 4:**
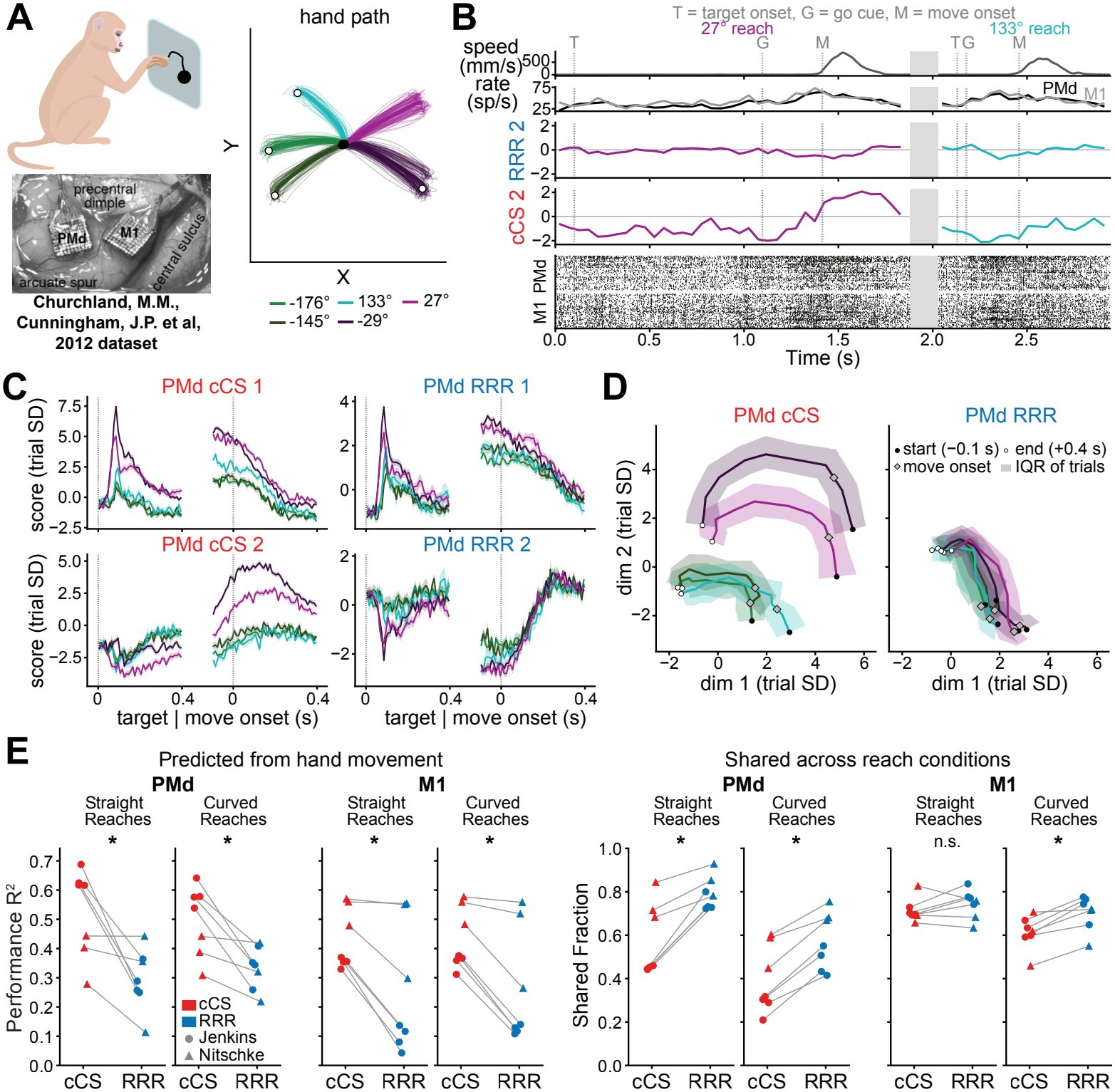
Contrastive communication subspaces separate direction-specific activity in premotor and motor cortex from a condition-invariant movement signal. (**A**) Left: delayed reaching task and location of the PMd and M1 recording arrays [19]. Right: hand paths of the straight reaches of the example session (J 2009-09-16, 462 trials), from movement onset (black dot) to movement end (white dot), for single trials (thin) and their mean for each reach direction (thick). Leftward reaches are shown in green and rightward reaches in purple; the same colors are used in B–D. (**B**) Two example trials (27° and 133° reaches); the gray band separates the two trials, which were not recorded consecutively. From top to bottom: hand speed, population firing rate of PMd (black) and M1 (gray) units, held-out PMd activity projected onto the second RRR and cCS dimensions, and spike rasters of PMd and M1 units. T, G, and M mark target onset, go cue, and movement onset. (**C**) Held-out PMd activity projected onto the first (top) and second (bottom) dimensions of cCS (left) and RRR (right), averaged by reach direction (mean ± s.e.m. over trials). In each panel, the left segment is aligned to target onset (trials whose go cue came more than 0.4 s later, *n* = 278) and the right segment to movement onset (*n* = 462). (**D**) Mean held-out PMd scores on dimensions 1 and 2 of cCS (left) and RRR (right) for each reach direction during the movement epoch, from 0.1 s before (black dot) to 0.4 s after (white dot) movement onset (diamond). Shaded bands, 25th to 75th percentiles of single trials. The dimensions were not rotated or aligned to the hand. Scores in C and D are in units of the standard deviation of single trials around the mean of their reach direction (trial SD; see Methods). (**E**) Comparison of the held-out movement-epoch scores on dimensions 1–3 of cCS (red) and RRR (blue), for PMd and M1 in straight and curved reaches. Left: cross-validated *R*^2^ of single-trial scores predicted from hand position, velocity, and speed. Right: shared fraction, the fraction of the variance of the condition-averaged scores that is common to all reach conditions (barrier layout × target; see Methods). Each line is one session (monkey J: circles, 4 sessions; monkey N: triangles, 3 sessions). Above each plot: *, *p* < 0.05; n.s., not significant (two-sided Wilcoxon signed-rank tests)

In an example session with straight reaches to five targets, both leading RRR dimensions followed a similar time course for every reach direction (Fig 4B–C). The first responded after target onset and again around movement onset, with differences between directions mostly in its amplitude, and the second rose after movement onset by a similar amount for every direction, consistent with the condition-invariant signal. In contrast, both leading cCS dimensions separated the reach directions. The first separated rightward from leftward reaches ∼100 ms after target onset, before the go cue, and remained separated throughout the movement, whereas the second separated them only after movement onset. As a result, the cCS trajectories of rightward and leftward reaches occupied separate regions of the subspace, whereas the RRR trajectories of all directions followed a common path (Fig 4D).

To quantify this across sessions, we compared the scores of the first three dimensions of each subspace during movement in 7 sessions from the two monkeys (Fig 4E). We first asked how well hand movement (position, velocity, and speed) predicted the scores on single trials. Because hand movement in straight reaches is largely determined by reach direction, we also analyzed trials in which barriers forced curved reaches. Hand movement explained more of the cCS scores than of the RRR scores in every session, in both PMd (straight reaches: median *R*^2^ = 0.62 vs. 0.29; curved reaches: 0.54 vs. 0.34) and M1 (straight: 0.37 vs. 0.14; curved: 0.38 vs. 0.14; *p* = 0.016 for all four comparisons, the smallest value possible with 7 sessions). The size of the difference varied between monkeys: the cCS advantage in *R*^2^ was 0.17–0.44 in monkey J, but only 0.00–0.22 in monkey N.

We then asked how much of each signal was common to all reaches. We averaged the scores over the trials of each reach condition (barrier layout × target) and computed the shared fraction: the variance over time of the average across conditions, divided by the sum of this variance and the variance of the individual conditions around that average (see Methods). In PMd, the shared fraction was higher for RRR than for cCS in every session, for both straight (0.78 vs. 0.46; *p* = 0.016) and curved reaches (0.55 vs. 0.32; *p* = 0.016). In M1, it was higher for RRR in every session for curved reaches (0.72 vs. 0.62; *p* = 0.016), but not consistently for straight reaches (0.76 vs. 0.70; *p* = 0.297), where it was higher for RRR in all 4 sessions of monkey J and for cCS in all 3 sessions of monkey N. Thus, the leading cCS dimensions were more closely related to hand movement on single trials, whereas a larger fraction of the signal in the leading conventional dimensions was shared across reaches, most consistently in PMd.

## 3. Discussion

Communication subspaces are widely used to study how brain regions interact, often with the implicit assumption that their leading dimensions reflect the communication of interest. Here we show that this assumption can fail because these dimensions can instead reflect activity that is shared across regions but is not specific to the task. In Neuropixels recordings, the leading dimensions of conventional communication subspaces tracked the spontaneous movements of the animal (Fig 1). In a network model with a known communication channel, they reflected a common input intended to model movement-evoked activity, and the task information appeared only in later dimensions (Fig 2). In an example recording from visual cortex and superior colliculus, they resembled the wheel movements performed by the animal (Fig 3), and in premotor and motor cortex they mostly carried a general movement-related signal that was not specific for reach direction (Fig 4). By contrasting two conditions, cCS suppressed this shared activity and revealed dimensions related to the task, without requiring any measurement or characterization of the activity being removed.

These results have implications for how we interpret communication subspaces. Methods such as RRR and CCA are not at fault: they find the strongest coupling between two regions, which is what they were designed to do. The problem arises when the strongest coupling is interpreted as task-relevant communication. Global activity related to movement and arousal is present across much of the brain [10, 11, 12], so it can contribute to the communication subspace of almost any pair of regions. Consistent with this, movement was most strongly correlated with the first subspace dimension in a recent study of brain-wide networks [9]. Subtracting the average response to each stimulus or trial type, a common preprocessing step, does not solve this problem, because spontaneous movements and arousal vary from trial to trial and therefore remain in the residual activity. We suggest that studies of communication subspaces test whether the leading dimensions are related to movement or other measured behavioral variables before interpreting them as task-relevant communication between specific regions.

This issue is especially relevant for studies that compare communication between different experimental conditions [7, 9]. When a communication subspace is estimated separately in each condition, the same global activity can dominate both estimates. The two subspaces will then appear similar even if a weaker channel has changed, whereas a difference in movement or arousal between conditions can appear as a change in communication. In our network model, the label information was present in the RRR subspace, but only after the 10 dimensions of the common input (Fig 2I), and we could identify it only because we knew what to look for. cCS addresses this by comparing the two conditions directly, which places the coupling that differs between them in its leading dimensions. An alternative is to measure the global activity and regress it out. This is a reasonable approach when the relevant variables are recorded, but externally-observable variables such as movement and pupil diameter can only account for a relatively small proportion of global activity fluctuations. We did not compare the two approaches here, and they could also be combined.

The reaching data show that cCS can also be useful beyond removing activity that is present in both conditions. The condition-invariant signal in motor cortex [18] is related to the movement itself, so it was not matched between the movement and hold epochs. Nevertheless, the leading cCS dimensions carried more information about the direction of the reach than those of RRR. One possible explanation is that cCS measures changes in coupling relative to the total coupling, so a signal does not appear in the leading dimensions only because it is large. This suggests that cCS can help identify weaker signals related to the content of a behavior, in addition to those related to its occurrence.

cCS builds on contrastive methods developed for single populations [14, 15] and extends them to the coupling between two populations. It is also related to methods that decompose paired datasets into common and condition-specific components [20]. As with any contrastive method, its results depend on the choice of condition *B*, which should contain the global activity that the investigator wishes to remove but not the communication of interest. For example, the intervals between stimuli are a suitable baseline for slow fluctuations in behavior, because they are sampled close in time to the stimuli. If condition *B* contains less movement than condition *A*, movement-related activity may remain in the cCS dimensions. The choice of condition *B* is therefore an important part of the experimental design, and we recommend comparing behavior between the two conditions whenever it is recorded.

It is also important to consider what cCS does not measure. First, like other communication subspace methods, cCS measures coupling, not causal influence. A change in coupling can arise from a direct projection, a common input, or a change in the local dynamics of either region. Second, a change in coupling is not necessarily specific to the two regions. We recommend within-region controls before interpreting cCS dimensions as communication between specific regions. Third, because each condition is centered separately, cCS does not detect changes that occur only in the mean firing rate of a region.

This study has several limitations. The visual cortex and superior colliculus result is shown in one example session, and a similar contralateral, contrast-graded dimension was found in only two of the nine sessions we tested, so it should be interpreted as an illustration rather than as a general property of this pathway. In addition, movement was more frequent in the baseline condition than in the stimulus condition of that dataset, so the two were not matched. The subspaces in the visual cortex and superior colliculus example were fit and evaluated on the same data, unlike those in the other analyses. We did not establish a statistical test for the number of significant cCS dimensions, which will require comparing the objective values with an appropriate null distribution. Finally, cCS is linear, considers only simultaneous activity, and compares only two conditions. Extensions to time-lagged interactions, multiple conditions, or nonlinear models could be valuable for specific questions, but we leave their development for future work.

As recordings from many brain regions become routine [3], separating communication between specific regions from activity shared across the brain will become increasingly important. Our results indicate that the strongest coupling between two regions should not be assumed to be the most relevant to the task, and that contrasting conditions offers a practical way to find the communication it masks. cCS is not specific to spiking activity and can be applied to other simultaneously recorded signals, such as calcium imaging or local field potentials. We anticipate that cCS, together with the open-source `commsubspace` package, will be a useful tool for studying how communication between brain regions changes across behavioral states, task conditions, learning, and disease.

## Data and code availability

The International Brain Laboratory data are publicly available and were accessed through the Open Neurophysiology Environment (ONE) interface [3]. The Neuropixels recordings were previously published [16] and are available upon request. The network model is fully specified in Methods. The `commsubspace` package, which implements cCS, RRR, and CCA, is open source (MIT license) and available at https://github.com/eliezyer/commsubspace and from PyPI. Code to reproduce all analyses and figures will be available upon publication.

## Author contributions

E.F.O. and L.S. conceived the study. E.F.O. developed the method, wrote the software, performed the analyses, and wrote the manuscript. S.K. and R.B.B. assisted with data collection and analysis. L.S. supervised the project and edited the manuscript.

## Acknowledgments

We thank Adam Kohn and Ruben Coen-Cagli for valuable conversations and comments on the manuscript, and the International Brain Laboratory for making their data publicly available. L.S. was supported by funds from the National Institute on Drug Abuse (DP1DA051608, R01DA051652, and R21DA057695), the Keck Foundation, the Whitehall Foundation, and the McManus Charitable Trust. R.B.B. was supported by a NARSAD Young Investigator Award, a Simons Bridge to Independence Award, a Whitehall Award, and National Institutes of Health (NIH) grants R01EY034617, R21MH133097, and R01EY034310.

## 4. Methods

### 4.1 Communication subspace methods as decompositions of the cross-covariance matrix

Our motivation for cCS stems from the observation that the methods most widely used to estimate communication subspaces are all decompositions of the same object, the cross-covariance matrix between two regions. We will first review these methods in a common notation, leading with reduced-rank regression (RRR), then describe how cCS extends them to contrast two conditions.

Let **R**_1_ and **R**_2_ be the data matrices of region 1 and region 2, of size *T*× *p* and *T*× *q* (time bins ×neurons), with each column centered. We define the covariance matrices of each region and their cross-covariance matrix as

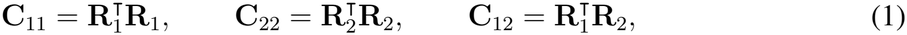

of size *p* ×*p, q* ×*q*, and *p* ×*q*, respectively. We assume that **C**_11_ and **C**_22_ are positive definite wherever their inverses are used. Each method finds pairs of vectors **u** (in region 1) and **v** (in region 2), and the activity of each region projected onto them, **R**_1_**u** and **R**_2_**v**, defines a dimension of the communication subspace. We omit the factor 1*/T* , which does not change the solutions below.

### Reduced-rank regression

RRR predicts the activity of the target region from the activity of the source region with a coefficient matrix of rank *r* [4]:

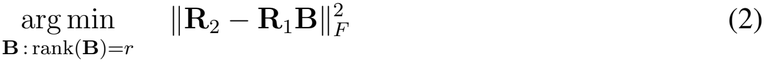

where **B** is a *p* ×*q* matrix and ∥ · ∥_*F*_ is the Frobenius norm. This problem can be solved by the singular value decomposition (SVD) of the cross-covariance after whitening the source region,

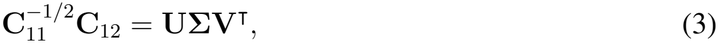

which yields 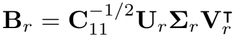 , where **U**_*r*_,Σ_*r*_, and **V**_*r*_ contain the *r* leading singular vectors and values. The columns of 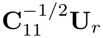 are the source-region dimensions (the “predictive dimensions” [4]), and the columns of **V**_*r*_ are the target-region dimensions they predict. Equivalently, each pair of dimensions maximizes

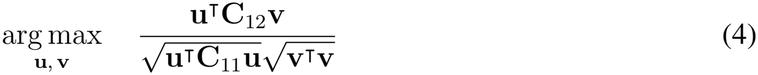

In other words, RRR normalizes the coupling by the variance of the source region but not of the target region. In practice, **C**_11_ is often replaced by **C**_11_ + *λ***I** (ridge regularization) to stabilize its inverse.

#### Partial least squares

In its PLS-SVD form, partial least squares finds the pair of patterns whose activity covaries the most between the two regions, without any normalization:

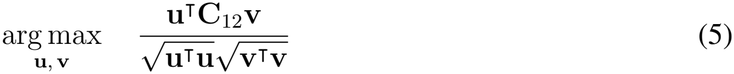

This problem is solved directly by the SVD of **C**_12_, with **u**_*i*_ and **v**_*i*_ the left and right singular vectors.

#### Canonical correlation analysis

Canonical correlation analysis (CCA) [21] finds the pair of patterns whose activity is most correlated, normalizing by the variance of both regions:

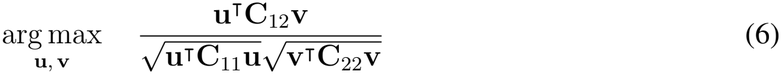

This problem is solved by the SVD of the cross-covariance whitened on both sides, 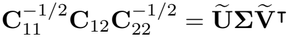 , with 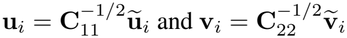 ; the singular values are the canonical correlations.

#### A common form

Eqs (4)–(6) are all special cases of

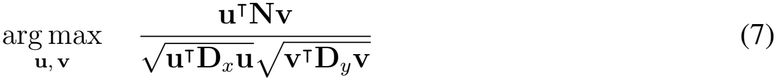

with numerator **N** = **C**_12_ and positive definite normalization matrices (**D**_*x*_, **D**_*y*_) = (**C**_11_, **I**) for RRR, (**I, I**) for PLS, and (**C**_11_, **C**_22_) for CCA. For any such choice, substituting 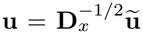 and 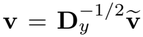 reduces Eq (7) to the maximization of 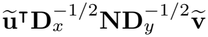 over unit vectors, which is solved by the SVD of 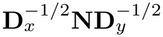. The three methods therefore differ only in how they normalize the cross-covariance before decomposing it, and all of them find the dimensions with the strongest coupling within a single dataset. None of them uses information from a second condition.

### 4.2 Contrastive communication subspaces Objective function

cCS uses the same form, Eq (7), with a numerator and normalization matrices chosen to contrast two conditions. Let **C**_*A*_ and **C**_*B*_ be the *p* × *q* cross-covariance matrices of the same two regions in condition *A* and condition *B*. The numerator is their difference, **C**_1_ = **C**_*A*_ − **C**_*B*_, which favors pairs of patterns whose coupling is stronger in condition *A* than in condition *B*. Using this numerator alone (with **D**_*x*_ = **D**_*y*_ = **I**) is the cross-covariance analog of contrastive PCA [14], and it inherits its bias: in noisy, finitely sampled data, the estimation error of **C**_*A*_ and **C**_*B*_ is largest along the directions with the strongest coupling, so the difference is dominated by high-coupling directions shared by both conditions [15]. To penalize these directions, we normalize by the coupling in either condition. The cCS objective function is

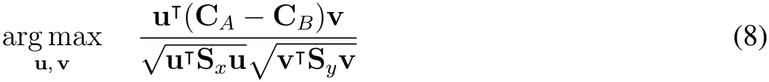

with

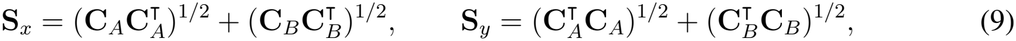

where (·)^1/2^ denotes the symmetric matrix square root. Unlike RRR, PLS, and CCA, whose normalization matrices are the covariances of each region, cCS normalizes by matrices built from the cross-covariances themselves. If **C** = **UΣV**^⊺^ is the SVD of a cross-covariance, then (**CC**^⊺^)^1/2^ = **UΣU**^⊺^ and (**C**^⊺^**C**)^1/2^ = **VΣV**^⊺^, so **u**^⊺^(**CC**^⊺^)^1/2^**u** measures how strongly the pattern **u** in region 1 is coupled to region 2, and **v**^⊺^(**C**^⊺^**C**)^1/2^**v** measures the same for the pattern **v** in region 2. **S**_*x*_ and **S**_*y*_ are therefore the total coupling energy of each region in both conditions. Because the penalty and the sampling error both grow with the coupling, cCS maximizes relative, rather than absolute, changes in coupling.

#### Range of the objective

The objective value of each cCS dimension is bounded between 0 and 1. By the Cauchy–Schwarz inequality, for any cross-covariance **C**,

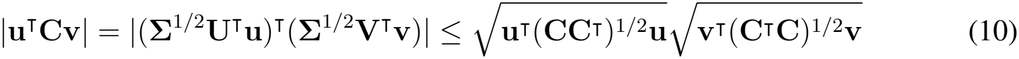

Applying Eq (10) to **C**_*A*_ and **C**_*B*_, then the Cauchy–Schwarz inequality again to the sum of the two terms, gives 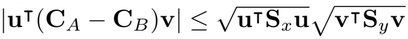. The objective value *σ*_*i*_ of each dimension therefore falls in the range [0, 1] and can be read as an index of the form (*A* − *B*)/(*A* + *B*), analogous to generalized contrastive PCA v4.0 [15]. A value of *σ*_*i*_ close to 0 means that their coupling is similar in both conditions, and *σ*_*i*_ close to 1 means that it differs strongly, either because the pair is coupled in only one condition or because its coupling reverses sign between conditions. The two cases can be distinguished from the coupling in each condition (Eq (15)). Because Eq (8) treats the two conditions symmetrically, exchanging *A* and *B* yields the same dimensions.

#### Solution

Eq (8) is a generalized Rayleigh quotient. Stacking the unknown vectors as **z** = [**u**^⊺^, **v**^⊺^]^⊺^, its stationary points satisfy the symmetric generalized eigenvalue problem

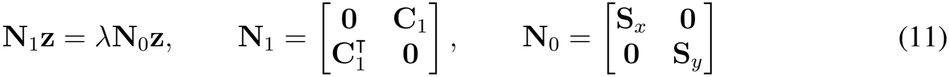

Because **N**_0_ is block diagonal, this problem reduces to an SVD, as in Eq (7). We eigendecompose each block, 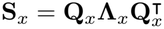 and 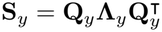 , and keep the eigenvectors whose eigenvalues exceed the usual numerical-rank threshold, *λ > mϵ λ*_max_, where *m* is the size of the block and *ϵ* is machine precision. Collecting them in **Q**_*x,r*_, **Λ**_*x,r*_ (*r*_*x*_ columns) and **Q**_*y,r*_ , **Λ**_*y,r*_ (*r*_*y*_ columns), we define the whitening matrices 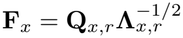 and 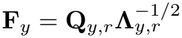 which satisfy 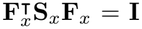 and 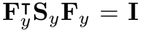. Directions in which a normalization matrix is numerically zero are thereby excluded, and no ridge term is needed. Substituting 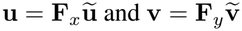 yields the SVD of the whitened contrast

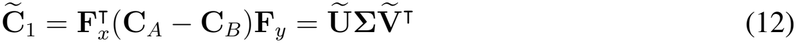

of size *r*_*x*_ × *r*_*y*_. The nonzero eigenvalues of Eq (11) are ±*σ*_*i*_, with eigenvectors 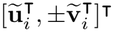 in the whitened space; the eigenvector for −*σ*_*i*_ describes the same pair of patterns with the sign of **v** reversed and carries no additional information. The cCS dimensions are recovered by undoing the whitening,

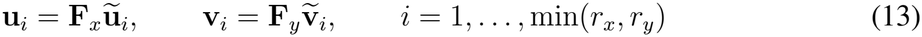

and the objective value of dimension *i* is *σ*_*i*_. Because the objective does not depend on the scale of **u** and **v**, we report them rescaled to unit Euclidean norm. As with generalized contrastive PCA [15], the cCS dimensions are orthogonal in the whitened space, not in the original neural space.

#### Normalization of the data

Before computing the cross-covariances, the activity of each region in each condition is z-scored and each column is scaled to unit norm, so that **C**_*A*_ and **C**_*B*_ are cross-correlation matrices. This makes the two conditions comparable even when they contain different numbers of time bins or different overall firing rates. Because each condition is centered separately, cCS compares the covariation of activity between regions, not changes in mean firing rate between conditions.

#### Support basis

To reduce computation and avoid numerically empty directions, we solve the problem inside a support basis that contains every direction with coupling in either condition. For region 1, the basis is formed by the left singular vectors of the concatenated matrix [**C**_*A*_ **C**_*B*_] (*p* × 2*q*), and for region 2 by the left singular vectors of 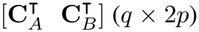, keeping the singular vectors above the numerical-rank threshold. Denoting these bases **J**_1_ (*p* × *m*_1_) and **J**_2_ (*q* ×*m*_2_), Eqs (8)–(13) are computed with the projected cross-covariances 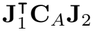 and 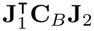, and the resulting vectors are mapped back to neuron space as **J**_1_**u**_*i*_ and **J**_2_**v**_*i*_. The number of basis dimensions can optionally be capped, but we did not limit it in any analysis.

#### Noise floor

The normalization in Eq (9) introduces a second problem, which follows from the structure of the objective rather than from the data. Let *p* ≥ *q*, let **C**_*A*_ and **C**_*B*_ each have rank *q*, and let *r* = rank [**C**_*A*_ **C**_*B*_] be their joint rank. Without a correction, at least *r* − *q* singular values of the cCS objective are exactly 1, independently of how much the coupling differs between conditions. To see this, let 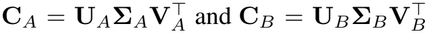 be the thin SVDs, and define 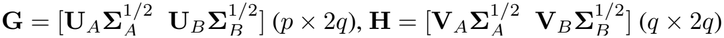, and **K** = diag(**I**_*q*_, −**I**_*q*_). Then **S**_*x*_ = **GG**^⊤^, **S**_*y*_ = **HH**^⊤^, and **C**_*A*_ − **C**_*B*_ = **GKH**^⊤^, so the *σ*_*i*_ are the cosines of the principal angles between the row space of **G**, which has dimension *r*, and that of **HK**, which has dimension *q*. Both are subspaces of a 2*q*-dimensional space, so they intersect in at least *r* + *q* − 2*q* = *r* − *q* dimensions, and *σ*_*i*_ = 1 in each of them. Because estimation noise makes [**C**_*A*_ **C**_*B*_] generically of rank min(*p*, 2*q*), this saturation occurs in finite data whenever *p > q*, and even two cross-covariances that differ only by noise can produce *σ*_*i*_ = 1. For example, for **C**_*A*_ = (1, 0)^⊺^ and **C**_*B*_ = (1, *ϵ*)^⊺^, the singular value is 0 when *ϵ* = 0 but 1 for any *ϵ* ≠ 0. Saturated dimensions are also tied, so their individual patterns and their order are not identifiable. Saturation arises because the denominators can be arbitrarily small in directions where the coupling is weak. We therefore bound the singular values entering the denominators from below by a noise floor *τ* , the size that the singular values of a cross-covariance between two unrelated populations would reach from finite sampling alone. This breaks the rank-forced identity and reduces the influence of coupling comparable to estimation noise. The floor is a regularization and does not provide a test of statistical significance.

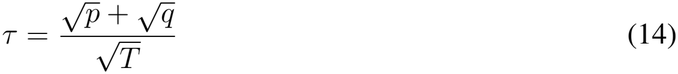

[22], computed separately for each condition with its own number of time bins *T*. The square roots in Eq (9) are then computed as (**CC**^⊺^)^1/2^ = **U** max(**Σ**, *τ* **I**)**U**^⊺^ and (**C**^⊺^**C**)^1/2^ = **V** max(**Σ**, *τ* **I**)**V**^⊺^, where the maximum is taken element-wise over all singular values, including the zero singular values of directions outside the range of **C**. The noise floor changes only the denominators, not the numerator. Because Eq (14) assumes independent samples, it underestimates the noise in autocorrelated data such as binned spike trains; the floor can be raised by replacing *T* with an effective number of independent samples, but we used the number of time bins in all analyses, so the floor we applied is likely lower than the true noise level.

#### Ordering of the dimensions

The SVD in Eq (12) returns nonnegative *σ*_*i*_ for all dimensions. However, a pair of patterns whose coupling is stronger in condition *B* also yields a positive *σ*_*i*_, because reversing the sign of **v** reverses the sign of the numerator. To distinguish the two cases, we compute for each dimension its coupling in each condition, 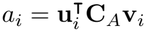 and 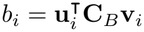, and the dominance index

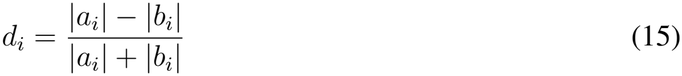

which is positive when the coupling is stronger in condition *A* and negative when it is stronger in condition *B*. We sort the dimensions by *σ*_*i*_ sign(*d*_*i*_) in descending order, so that the dimensions enriched in condition *A* come first, in decreasing order of *σ*_*i*_, and those enriched in condition *B* come last. One caveat is that a pair of patterns whose coupling reverses sign between conditions has |*a*_*i*_ |≈ |*b*_*i*_| ; its dominance index is then close to zero, and its position at the beginning or end of the list is arbitrary.

#### Algorithm

In summary, cCS is computed as follows:

1. Z-score the activity of each region in each condition and scale each column to unit norm.
2. Compute the cross-covariance matrices **C**_*A*_ and **C**_*B*_ and the noise floors *τ*_*A*_ and *τ*_*B*_ (Eq (14)).
3. Find the support bases **J**_1_ and **J**_2_ and project **C**_*A*_ and **C**_*B*_ onto them.
4. Compute **S**_*x*_ and **S**_*y*_ from the floored matrix square roots (Eq (9)) and their whitening matrices **F**_*x*_ and **F**_*y*_.
5. Compute the SVD of the whitened contrast 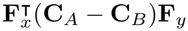 (Eq (12)).
6. Map the singular vectors back to neuron space, 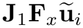 and 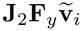, and rescale them to unit norm.
7. Sort the dimensions by *σ*_*i*_ sign(*d*_*i*_) (Eq (15)).

The activity of each region is projected onto the cCS dimensions as **R**_1_**u**_*i*_ and **R**_2_**v**_*i*_. cCS has no hyperparameters that need tuning. The `commsubspace` package also implements asymmetric variants in which the normalization contains only condition *B*, analogous to generalized contrastive PCA v2.0 and v3.0 [15]; all analyses in this work used the symmetric objective in Eq (8) (method `normalized_index`).

### 4.3 Fitting reduced-rank regression

Throughout this work, we compared cCS with RRR (Eq (2)), the most widely used method to estimate a communication subspace. We used the implementation in the `commsubspace` package, which first fits a full-rank ridge regression, with the ridge penalty selected by 5-fold cross-validation, and then constrains the coefficients to the *r* principal directions of the predicted target activity. The source loadings of the RRR dimensions are the full-rank coefficients projected onto these *r* directions, and the source-region RRR scores are obtained by projecting source activity onto these loadings. When the rank was selected from the data, we used 5-fold cross-validation with contiguous folds and selected the smallest rank whose cross-validated *R*^2^ was within one standard error of the best rank. Unless stated otherwise, RRR was fit only on condition *A*, because conventional communication subspace analyses do not take a second condition into account.

### 4.4 Neuropixels recordings during visual stimulation

#### Dataset

We used a previously published dataset [16], with the experimental details listed in the original publication. In brief, mice were implanted with Neuropixels probes and recorded while head-fixed, during both wakefulness and sleep. During wakefulness, the animals were presented with natural scene images (0.5-s presentations separated by ∼0.9-s inter-stimulus intervals). We analyzed 8 sessions from 2 mice in which visual stimuli were presented. We used only awake periods and excluded periods of optogenetic stimulation.

The face of the animal was illuminated with infrared LEDs and recorded at 30 Hz with a camera fitted with an infrared filter, and video frames were aligned to the electrophysiological recordings using digital pulses. Face motion was extracted in the original publication with Facemap [23], excluding regions around the eyes to avoid contamination by the pupil. We used the resulting principal components of the face-motion energy, computed by singular value decomposition of the absolute difference between consecutive video frames.

#### Preprocessing

Spike-sorted single units and multi-unit clusters were binned in 100-ms bins and assigned to brain regions according to the channel of their largest waveform and the histological probe location. Labels were merged into six regions: hippocampus (CA1 and CA3), striatum (caudate-putamen and nucleus accumbens), midbrain, retrosplenial cortex, thalamus, and visual cortex. To exclude units that were lost or drifted during the recording, we divided each session into 10-min blocks and excluded units with no spikes in at least one fifth of the blocks. We also excluded units with a firing rate below 0.01 Hz in either condition. Regions with 30 or fewer units were excluded. We analyzed every pair of regions recorded in the same session, yielding 71 session ×region-pair combinations. For RRR, the region with more units was used as the source region and the other region as the target region. Condition *A* consisted of the 100-ms bins during visual stimulation. Condition *B* consisted of the bins that fell entirely within an inter-stimulus interval.

#### Cross-validation

All analyses were cross-validated with 5 contiguous blocks of the visual stimulation bins, so that training and held-out data were separated in time. For each fold, RRR was fit on the training bins of condition *A*. cCS was fit by contrasting the same training bins (condition *A*) with all inter-stimulus-interval bins outside the time span of the held-out block (condition *B*), so that no condition-*B* bin overlapped with the held-out data. Spike counts in condition *A* were z-scored with the mean and standard deviation of the training bins, which were also applied to the held-out bins; condition-*B* counts were z-scored with their own statistics. We used the method `normalized_index` of the `commsubspace` package (see Contrastive communication subspaces). For cCS, the training counts of each region in each condition were centered and each column was scaled to unit norm, so that **C**_*A*_ and **C**_*B*_ are cross-correlation matrices and both conditions are weighted equally. A unit without spikes in the training bins of one condition was set to zero in that condition. All results were computed on the source-region scores of the held-out bins.

#### Correlation with face motion

For Fig 1D, we fit RRR with rank 10 and kept the first 10 cCS dimensions. For each dimension, we computed the Pearson correlation between its source-region score and the first principal component of face motion. Because neural activity may lead or lag face motion, we selected the lag (within ±5 bins, i.e., ±0.5 s) that maximized the absolute correlation in the training bins, and applied the same lag to the held-out bins. The sign of a dimension is arbitrary, so each dimension was oriented so that its correlation in the training bins was positive. Correlations were averaged across folds within each session × region-pair combination, and the mean and s.e.m. were computed across combinations. RRR and cCS were compared for each dimension with a paired Wilcoxon signed-rank test, with Holm correction across dimensions.

#### Face-motion variance explained

For Fig 1E, we quantified how much of the variance of each subspace dimension can be explained by face motion. For each fold and dimension, we fit a ridge regression predicting the score from the first 20 principal components of face motion (z-scored with training statistics, at zero lag) on the training bins, with the ridge penalty selected from 13 values log-spaced between 10^*−*2^ and 10^4^ by 5-fold contiguous cross-validation within the training bins. We then computed the *R*^2^ on the held-out bins. Firing rates drift slowly during a session, which shifts the mean of the scores between training and held-out blocks, and face motion cannot predict such shifts. We therefore removed the difference between the held-out means of the prediction and of the score before computing *R*^2^, so that *R*^2^ reflects only the fluctuations of the score. The variance explained is reported as 100 × *R*^2^.

#### Face-motion decoding

For Fig 1F–G, we asked how much face-motion information the subspaces retain as a whole. For each fold, we trained a decoder predicting all face-motion components from the z-scored activity of the full source population (RRR with rank 16, face motion mean-centered with training statistics). The rank of the RRR communication subspace was selected by cross-validation within the training bins (one-standard-error rule, maximum rank 16), with a single rank shared by all folds of a region pair, and cCS was restricted to the same number of dimensions. The held-out source activity was then projected onto the orthonormalized loadings of each subspace and back to neuron space, and the decoder was applied to this reduced activity. Decoding performance was quantified as the held-out *R*^2^ over all face-motion components, 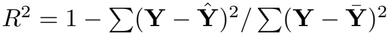 , where 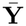 is the held-out mean. With this definition, *R*^2^ ≤ 0 indicates that the prediction is no better than the mean.

### 4.5 Two-area recurrent network model

#### Network

We simulated two recurrently connected rate networks in discrete time, a primary area (RNN1) and a higher area (RNN2), each with 200 units. The state **x** of each area obeys

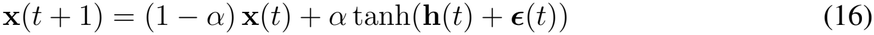

where *α* = Δ*t/τ* = 1/3, ***ϵ***(*t*) is independent Gaussian state noise (s.d. 0.02), and **h**(*t*) is the input to the area. Each area has fixed random recurrent weights (Gaussian, rescaled to a spectral radius of 1.2). The input to RNN1 contains its recurrent input, the sensory input, and the common input; the input to RNN2 contains its recurrent input, the common input, and the previous state of RNN1 through the inter-areal weights **W**. RNN2 receives no direct sensory input. Sensory input reaches only a random 20% of the RNN1 units, through fixed weights drawn from *N*(1, 0.1^2^). The inter-areal weights **W** originate only from a different random 35% of the RNN1 units (“projection” units, disjoint from the sensory units), with 15% connection density within these units. Sensory information can therefore reach RNN2 only through the recurrent dynamics of RNN1. A scalar readout of RNN2, 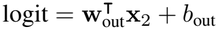, reports the trial label from the final state of the trial. All units started each trial at zero.

#### Inputs

Each trial lasts 210 time steps and has a label *y* = ±1. The sensory input *s*(*t*) is zero except during the evidence window (steps 90–159), where *s*(*t*) = 0.1 *y* + *η*(*t*) with *η*(*t*) ∼ *N*(0, 1) drawn independently at each step, so the evidence is weak and noisy. In addition, a 10-dimensional common input **z**(*t*) drives both areas on every trial through fixed random mixing matrices, with independent entries drawn from a Gaussian distribution with mean 0 and variance 1/10. Each dimension of **z**(*t*) is an AR(1) (discrete Ornstein–Uhlenbeck) process with a time constant of 12 steps, z-scored within each trial. Trials were generated in pairs with opposite labels and an identical common input, so that the common input carries no information about the label.

#### Training

Only the inter-areal weights **W** (within the connectivity mask, initialized from *N*(0, 0.01^2^)) and the readout **w**_out_, *b*_out_ were trained; all other weights were fixed after initialization. We minimized the binary cross-entropy of the readout, with an *L*_1_ penalty (10^−4^) and an *L*_2_ penalty (1.5 × 10^−4^) on **W**, and a penalty on the squared network states (5 × 10^−6^), using Adam (learning rate 2.5 × 10^−3^). Each epoch consisted of 25 steps on fresh minibatches of 64 trials (32 pairs with opposite labels). Test accuracy was evaluated after each epoch on 600 held-out trials, and training stopped once it reached 60%, or after 1000 epochs. Stopping just above chance mimics a weak communication channel. We trained 10 networks with independent initializations (seeds 10–19). Nine networks reached the stopping criterion (between 67 and 201 epochs); one network (seed 16) reached the 1000-epoch limit with a test accuracy of 57%.

#### Conditions and fitting

After training, each network was run on 600 new fitting trials. Condition *A* consisted of the 70 steps of the evidence window, and condition *B* of the 70 preceding steps (steps 20–89, after a 20-step burn-in from the initial state), during which the network receives the common input but no sensory input. Pooling all trials yielded 42,000 samples per condition. Each unit was z-scored with the mean and standard deviation of the pooled condition-*A* and condition-*B* samples, and cCS (method `normalized_index`) contrasted the RNN1–RNN2 cross-covariance of condition *A* with that of condition *B*. RRR predicting RNN2 from RNN1 was fit on the condition-*A* samples of all trials with a fixed rank of 12, and its data were z-scored with condition-*A* statistics. We analyzed the RNN2 scores of both methods during the evidence window. To evaluate the subspaces, we ran each network on 600 additional held-out trials, with independently drawn labels, sensory evidence, common input, and state noise. Held-out activity was z-scored with the statistics of the fitting trials and projected onto the dimensions estimated from them; the order and sign of the dimensions were also fixed from the fitting trials. All values in Fig 2I and the corresponding text were computed on the held-out trials, whereas Fig 2F–H show fitting trials.

#### Label separation and common-input prediction

To quantify the label information carried by each subspace dimension, we averaged its score over the evidence window of each trial and computed the discriminability index 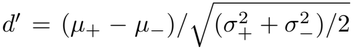 between the *y* = +1 and *y* = −1 trials, where *µ* and *σ*^2^ are the mean and variance of the trial-averaged scores. Because the sign of a dimension is arbitrary, we report |*d*′|. To quantify how much of each dimension is driven by the common input, we predicted its score at each time step from the 10 common-input signals at the same time step with linear regression, trained on the fitting trials, and computed the *R*^2^ on the held-out trials. For the single-trial examples (Fig 2F–G), the prediction model was trained on all other trials, excluding the trial with the opposite label that shared the same common input. To test whether label information was present before learning, we repeated the analysis, including the held-out evaluation, on each network before training. For display (Fig 2H), the sign of each dimension was set so that the mean score of *y* = +1 trials was above that of *y* = −1 trials. The |*d*′| of the first cCS and RRR dimensions was compared across networks with a two-sided Wilcoxon signed-rank test.

### 4.6 International Brain Laboratory recordings

#### Dataset

We used one session (subject NR_0021, 2022-07-08) of the publicly available International Brain Laboratory brain-wide map dataset [3], with the experimental details listed in the original publication. In brief, mice were trained to report the side (left or right) of a visual grating of varying contrast (0, 6.25, 12.5, 25, or 100%) by turning a wheel to move it to the center of the screen. After an initial block in which stimuli appeared on either side with equal probability, the probability of a right stimulus alternated between 20% and 80% in blocks of trials. Neurons were recorded with Neuropixels probes and spike sorted by the International Brain Laboratory. We selected this session because it contains a large number of simultaneous neurons recorded in primary visual cortex (VISp) and the superior colliculus (SC). The recorded hemisphere of VISp was determined from the coordinates of the recording channels; in this session VISp was in the left hemisphere, so right stimuli were contralateral.

#### Preprocessing

Spikes were binned in 50-ms bins. Condition *A* consisted of the stimulus period of each trial, from stimulus onset to 50 ms before the first wheel movement, so that it contains the stimulus response but not the movement itself. Condition *B* consisted of the inter-trial interval, from 1 s after the feedback of one trial to the stimulus onset of the next. Trials without a detected first movement were excluded. Units were included if their firing rate exceeded 0.1 Hz in both conditions. The spike counts of each region in each condition were z-scored.

#### Fitting and projections

RRR predicting SC from VISp was fit on the condition-*A* bins with rank 16. cCS (method `normalized_index`) contrasted the VISp–SC cross-covariance of condition *A* with that of condition *B*. To examine the responses of the subspace dimensions across the whole trial, we projected the VISp activity of every trial onto the VISp loadings of each method and aligned the resulting scores to stimulus onset (Fig 3C–D). Trials were separated by stimulus side and contrast, and the scores were averaged across trials. The sign of each dimension was set so that its response to high-contrast (≥0.5) contralateral stimuli, defined as the mean score 0.1–0.5 s after stimulus onset minus the mean score 0.1 s before it, was positive; the same sign was used for both stimulus sides and all contrast levels. Wheel speed was computed from the wheel position, resampled at 100 Hz, by finite differences, smoothed with a 50-ms moving average, and taken as the absolute value in rad/s. For the example in Fig 3B, the projections of the inter-trial bins were computed with the same loadings and z-scoring as those of the trials, and the window was selected post hoc.

### 4.7 Monkey reaching recordings

#### Dataset

We used the publicly available recordings of Churchland et al. [19] (DANDI Archive, dandiset 000070), with the experimental details listed in the original publication. In brief, two monkeys (J and N) performed a delayed reaching task. On each trial, the monkey held its hand on a central spot, a target appeared, and after a variable delay a go cue instructed the monkey to reach to the target. On maze trials, barriers placed between the starting spot and the target forced a curved reach. Neural activity was recorded simultaneously from dorsal premotor cortex (PMd) and primary motor cortex (M1) with two 96-electrode arrays, and hand position was tracked. We analyzed 8 sessions (monkey J: 2009-09-12, 2009-09-16, 2009-09-18, and 2009-09-23; monkey N: 2009-08-12, 2009-08-19, 2009-09-10, and 2010-09-23). We used non-discarded single-target trials and classified them as straight (no barriers) or curved (at least one barrier); straight and curved trials were analyzed separately. The example session in Fig 4A–D is J 2009-09-16, straight trials (96 PMd and 96 M1 units, 462 trials, 5 reach directions). The across-session summary (Fig 4E) used the straight and the curved trials of each session, analyzed separately. Session N 2009-08-19 had only 10 straight trials, all to a single target, so it was excluded from the summary; it was also excluded from the corresponding summary of the curved trials, in which it had only 103 trials and yielded unstable fits.

#### Preprocessing

Spikes were binned in 10-ms bins. Condition *A* was the movement epoch of each trial, from 0.1 s before to 0.4 s after movement onset, and condition *B* was the hold epoch of the same trial, the 0.5 s before target onset, when the hand rested on the central spot and no target was visible. Both epochs therefore contain the same number of bins. Trials were used if movement onset followed target onset and the hold epoch fell within the trial. Units with a mean firing rate below 0.01 Hz were excluded. As for the other datasets, the activity of each region was z-scored separately in each epoch before fitting, so that changes in the mean firing rate between the hold and the movement do not contribute to the contrast. To project the activity onto the fitted loadings, the spike counts of each region were instead z-scored with the mean and standard deviation of both epochs pooled, computed on the training trials only (see below), so that the projections retain differences in mean activity across epochs and reach directions.

#### Fitting and held-out projections

cCS contrasted the PMd–M1 cross-covariance of the movement epoch with that of the hold epoch. RRR predicting M1 from PMd was fit on the movement epoch with rank 3. To avoid evaluating the subspaces on the trials used to fit them, we split the trials into 5 folds stratified by reach direction (seed 0). For each fold, cCS and RRR were refit on the other 4 folds, the sign of each dimension was aligned to the fit on all trials, and the trials of the held-out fold, z-scored with the statistics of the training trials, were projected onto the PMd loadings of the refit (the RRR source loadings and the PMd side of cCS). In the example session, the loadings of the refits were similar to those of the fit on all trials (cosine similarity ≥0.96 for the first three dimensions of both methods). Reach directions within 10° of each other were merged. The sign of the first dimension of each method was set so that its mean over the movement epoch was positive, and the second cCS dimension was multiplied by −1 for display; the sign of a dimension is arbitrary. For Fig 4C, the delay epoch (0–0.4 s after target onset) was analyzed only in trials whose go cue came more than 0.4 s after target onset (278 of 462 trials). Scores in Fig 4C and D are expressed in units of trial standard deviation: for each method and dimension, the scores were divided by the standard deviation of single trials around the mean of their reach direction, computed in 50-ms bins of the movement epoch, pooled over directions, and averaged over bins. The same factor was used in all panels, and no mean was removed. In Fig 4D, the mean scores of each direction were computed in 50-ms bins, and the shaded band shows, in each bin, the 25th to 75th percentiles of the distance of single trials from the mean, measured perpendicular to the trajectory. Scores in Fig 4B were averaged in 50-ms bins. The two example trials in Fig 4B were chosen by eye among the trials of the two directions with the largest difference in held-out PMd cCS dimension 2 during the movement epoch, so they were selected post hoc.

#### Hand-movement models

For Fig 4E (left), we asked how much of the PMd and M1 scores on dimensions 1–3 can be predicted from hand movement alone, without reach direction. Both the subspaces and the regressions were cross-validated with the same 5 folds: for each fold, cCS and RRR were refit on the training trials, all trials were z-scored with the statistics of the training trials, projected onto the refit loadings, and averaged in 50-ms bins, and, in each bin of the movement epoch, ordinary least squares models were fit on the training trials and evaluated on the held-out trials. The predictors were hand position (*x, y*), velocity (*v*_*x*_, *v*_*y*_), and speed. Because neural activity precedes movement, the hand features were taken 0–200 ms after the neural bin, with the lead selected on the training trials. Predictors of the held-out trials were clipped to the range of the training trials. *R*^2^ was computed as 1 − ∑ SSE/ ∑ SST, pooled over held-out trials, bins, dimensions, and folds, with SST measured from the mean of each fold’s training trials.

#### Shared fraction

For Fig 4E (right), we asked how much of the signal was common to all reaches. The held-out scores on dimensions 1–3, in 50-ms bins of the movement epoch, were averaged over the trials of each reach condition, defined by the barrier layout and the target. Trials with novel mazes and conditions with fewer than 10 trials were excluded. The shared variance was the variance over time of the mean trace across conditions, multiplied by the number of conditions, and the specific variance was the summed squared deviation of the condition traces from that mean. We subtracted from each the variance expected from trial-to-trial noise, estimated from the s.e.m. of the condition averages. The shared fraction was the shared variance divided by the sum of the two, with each summed over the three dimension cCS and RRR were compared across sessions with two-sided Wilcoxon signed-rank tests.

### 4.8 Software

All analyses were performed in Python using NumPy, SciPy, scikit-learn, pynapple, and PyTorch (network model). RRR, CCA, and cCS were computed with the open-source `commsubspace` package (version 0.4.0; https://github.com/eliezyer/commsubspace, also installable from PyPI). Code to reproduce the figures will be available upon publication.

